# Mycorrhizal contribution to below-ground carbon stocks in forests is mediated by environmental conditions

**DOI:** 10.64898/2026.12.07.771883

**Authors:** Thomas L. Weeks, Robert A. Barber, Tom D. Brekke, Ellie Wilding, Rosey Jarvis, Holly Abbots, Angela Biro, Adam Kiani, Ollie Lindsay, George Meadows, Kaz Necşoi, Saskia Pearce, Sidney Reed, Morgan Rickards, Ella Serpell, Brandon Shaw, Ben Underwood, Maya Whitman, Elena I. Vanguelova, Carrie Andrew, Jill Kowal, Martin I. Bidartondo, Laura M. Suz

**Affiliations:** Ecosystem and Conservation Science, Jodrell Laboratory, Royal Botanic Gardens, Kew, London, UK; Department of Physical Environmental Sciences, Forest Research, Alice Holt Lodge, Farnham, Surrey, UK; Department of Life Sciences, Imperial College London, London, UK; Institut Botànic de Barcelona (IBB), CSIC-CMCNB, Passeig del Migdia s.n., 08039 Barcelona, Spain

**Keywords:** arbuscular mycorrhiza, soil carbon, Cenococcum, community composition, ectomycorrhiza, ericoid mycorrhiza, forests, fungi, nitrogen deposition, pH, phosphorus, soil

## Abstract

The above- and below-ground environment shapes the composition of mycorrhizal communities, yet the consequences of these compositional changes on soil condition remain unclear. A central feature of mycorrhizal fungi is their capacity to channel plant-captured carbon into stable soil reservoirs. Despite this capability, the extent to which mycorrhizas contribute to below-ground carbon stocks remains uncertain, in part due to a lack of high-resolution data on root-associated fungal communities across broad environmental gradients. Here, we expand upon two recently generated datasets containing high resolution mycorrhizal community data and *in situ* soil chemistry measurements across English forests, by incorporating mycorrhizal data obtained from additional forest sites in Scotland. Using these datasets, we assessed how soil carbon stocks and the mycorrhizal community differed across a wide range of environmental conditions. We then isolated the variation in soil carbon stocks attributable to mycorrhizal community composition after accounting for environmental and vegetation predictors. We found that both ectomycorrhizal and endomycorrhizal composition, alongside soil fungal biomass, were strong predictors of below-ground carbon stocks while environmental factors exerted primarily indirect effects by shaping the abundance and distribution of dominant mycorrhizal fungi. Across forests, nutrient enrichment was associated with increased prevalence of *Cenococcum geophilum,* while lower pH coincided with communities dominated by ericoid mycorrhizal fungi and species of the arbuscular mycorrhizal fungal genus *Nanoglomus*. Sites with a greater dominance of these taxa were predicted to store larger below-ground carbon stocks than expected when compared to sites with different mycorrhizal compositions. Together, these findings stress the importance of the mycorrhizal community for forest soil carbon storage and the need for carbon mitigation strategies that explicitly account for the effects of environmental changes on mycorrhizal composition and function.

## Introduction

Forests represent a critical component in the global carbon cycle, sequestering a significant portion of terrestrial carbon stocks (Bar-On et al., 2025; Crowther et al., 2015; Pan et al., 2011). However, anthropogenic pressures are reshaping the structure and processes of these ecosystems globally, threatening the services they provide. Many forested systems are nearing a tipping point, increasingly shifting from acting as carbon sinks to sources as the climatic effects of rising atmospheric CO_2_ levels (e.g. extreme events, rising temperatures and droughts), pollution, deforestation and degradation diminish their carbon storage capacity (Baccini et al., 2017; Gatti et al., 2021; Zhao et al., 2021). Therefore, understanding the mechanisms behind carbon storage and facilitating carbon retention in these systems is crucial to ensuring carbon remains sequestered for longer periods of time.

Soils represent the dominant carbon reservoir in forests (de Vos et al. 2015; de Vries 2003), storing up to 70% of total forest carbon across the UK (Vanguelova et al., 2013). However, the size of this reservoir is influenced by composition of the soil microbial community, as certain combinations of fungi and bacteria are more efficient at storing or decomposing carbon than others (Anthony et al. 2024; Clemmensen et al. 2015; Zhou, Wang, and Luo 2018). Among soil microbes, mycorrhizal fungi are of particular interest as they associate inter- or intra-cellularly with over 90% of land plants (Brundrett & Tedersoo, 2018; D. J. Read, 1991) and consume up to 30% of plant-fixed carbon (Drigo et al., 2010), which can be directly incorporated into the soil carbon, stabilised as biomass and necromass, or recalcitrant glycoproteins and soil aggregates (Hawkins et al. 2023; Treseder and Allen 2000; Zhu and Miller 2003). Meanwhile, mycorrhizas also influence carbon cycling through their effects on decomposition and nutrient dynamics (Choreño-Parra and Treseder 2024; Zhou et al. 2020), positioning them as key regulators of overall carbon storage.

To date, most observational studies linking mycorrhizas to soil carbon stocks rely upon bulk environmental DNA, which includes DNA from dormant spores, dead cells and transient taxa (Anthony et al., 2024; Vasco-Palacios et al., 2020), or on above-ground plant mycorrhizal types inferred from vegetation surveys rather than direct measurements of fungi (Averill et al., 2014; Barceló et al., 2022; Brzostek et al., 2013; Huang et al., 2022; Soudzilovskaia et al., 2019; K. Wang et al., 2023). Many of these studies are opportunistic, with survey designs that do not explicitly link field measurements to carbon stocks, whereas studies with more structured designs lack the spatial resolution required to scale results to ecosystem-level patterns (Barber et al., 2026). Consequently, previous research has generally lacked the ability to directly connect site-level community composition to carbon storage across broad environmental gradients.

The importance of mycorrhizal composition for below-ground carbon storage lies in the divergent functions of different mycorrhizal species. For instance, ectomycorrhizas (EcM), arbuscular mycorrhizas (AM) and ericoid mycorrhizas (ErM) allocate a portion of plant-fixed carbon directly into foraging structures (hyphae and mycelial cords or rhizomorphs) (Agerer, 2006; Gavito & Olsson, 2003) and reproductive structures or fruitbodies. However, the amount of carbon allocated to these structures and the persistence of this carbon in the soil varies among taxa due to inherent differences in growth-rate, structural complexity and investment in recalcitrant cell-wall compounds like melanin (Hawkins et al. 2023; Sanders et al. 1998). Similarly, many EcM species suppress decomposition rates through competition with soil microbes for inorganic nutrients (Gadgil & Gadgil, 1971), while others increase decomposition rates through actively mining soil organic matter (SOM) (Hodge et al., 2001; Hodge & Storer, 2015; Pérez-Tienda et al., 2012; Wu et al., 2005), or producing labile carbon exudates that upregulate, or “prime”, soil microbes to decompose SOM (Brzostek et al., 2013; Drake et al., 2011; Gorka et al., 2019; Grayston et al., 1997; Lindahl et al., 2021).

Different mycorrhizal fungi vary not only in their effects on carbon cycling, but also in their responses to environmental change. Previous studies have successfully shown that EcM root composition is affected by soil pH (Fernandez & See, 2025; Suz et al., 2014), precipitation (Tedersoo et al., 2012) and temperature (Tedersoo et al., 2012; van der Linde et al., 2018), while atmospheric nitrogen deposition causes major shifts in EcM composition (Cox et al., 2010; Suz et al., 2014; van der Linde et al., 2018), likely affecting tree nutritional status (van der Linde et al., 2018) and driving forests towards tipping points (Suz et al., 2021; Suz et al., 2022). Similarly, AM composition has been linked to soil nutrient content and pH in forest systems (Pereira et al., 2020; Vasco-Palacios et al., 2020) and community assembly appears to be shaped by climatic differences in AM dominated, non-forest systems (Weber et al., 2019). These patterns suggest that the contribution of mycorrhizal communities to long-term soil carbon storage likely depends on the specific composition of fungal communities, and by extension, the environmental drivers that shape them. However, studies that focus on site-collected data at large spatial scales have so far failed to establish a direct link between environmentally driven shifts in root-associated mycorrhizal composition and soil carbon storage.

In this study we bridge the gap between drivers of mycorrhizal compositional changes and the downstream effects on below-ground carbon storage. By leveraging high-resolution datasets from a structured survey of 37 forest sites across England, and seven additional sites in Scotland, we integrated plant and fungal IDs generated from 3,791 sequenced roots alongside *in situ* soil chemistry and predicted atmospheric and climatic conditions. This approach allows us to scale observations from the individual mycorrhizal root to regional soil carbon stocks to achieve three primary aims: i) elucidate the above- and below-ground drivers of mycorrhizal community assembly in forests in the UK; ii) link community composition to soil carbon stocks, and iii) shed light on the specific mycorrhizal taxa associated with increased or decreased soil carbon stocks.

## Materials and Methods

### Study sites and datasets

We used two complementary datasets generated as part of the Department for Environment, Food and Rural Affairs’ Natural Capital and Ecosystem Assessment programme (NCEA), the Mycorrhizal Baseline Dataset (Weeks et al., 2025), and a second dataset consisting of *in situ* soil chemistry measurements generated as part of the NFI+ BioSoil Soil Survey (Vanguelova, 2025). For the Mycorrhizal Baseline Dataset, we generated mycorrhizal data from 58 forest sites using published laboratory protocols, from which 37 had sufficient mycorrhizal community data for further analyses (see Supplementary materials; Figure S1). These NCEA datasets were compiled through a structured soil monitoring programme which ensured coupling of soil chemistry and mycorrhizal data to capture a comprehensive snapshot of the below-ground environment in forests. To bolster sample size and increase environmental gradients, we supplemented our dataset with seven additional Scottish conifer forest sites, increasing the number of forests to 44. Supplementary Scottish sites are monitored as part of the national BioSoil monitoring project (Vanguelova et al., 2013) and were processed following the same protocols as the NCEA’s English sites. The final dataset consisted of 28 broadleaf forests, four mixed forests and 12 conifer forests (Figure 1a).

**Figure 1:**
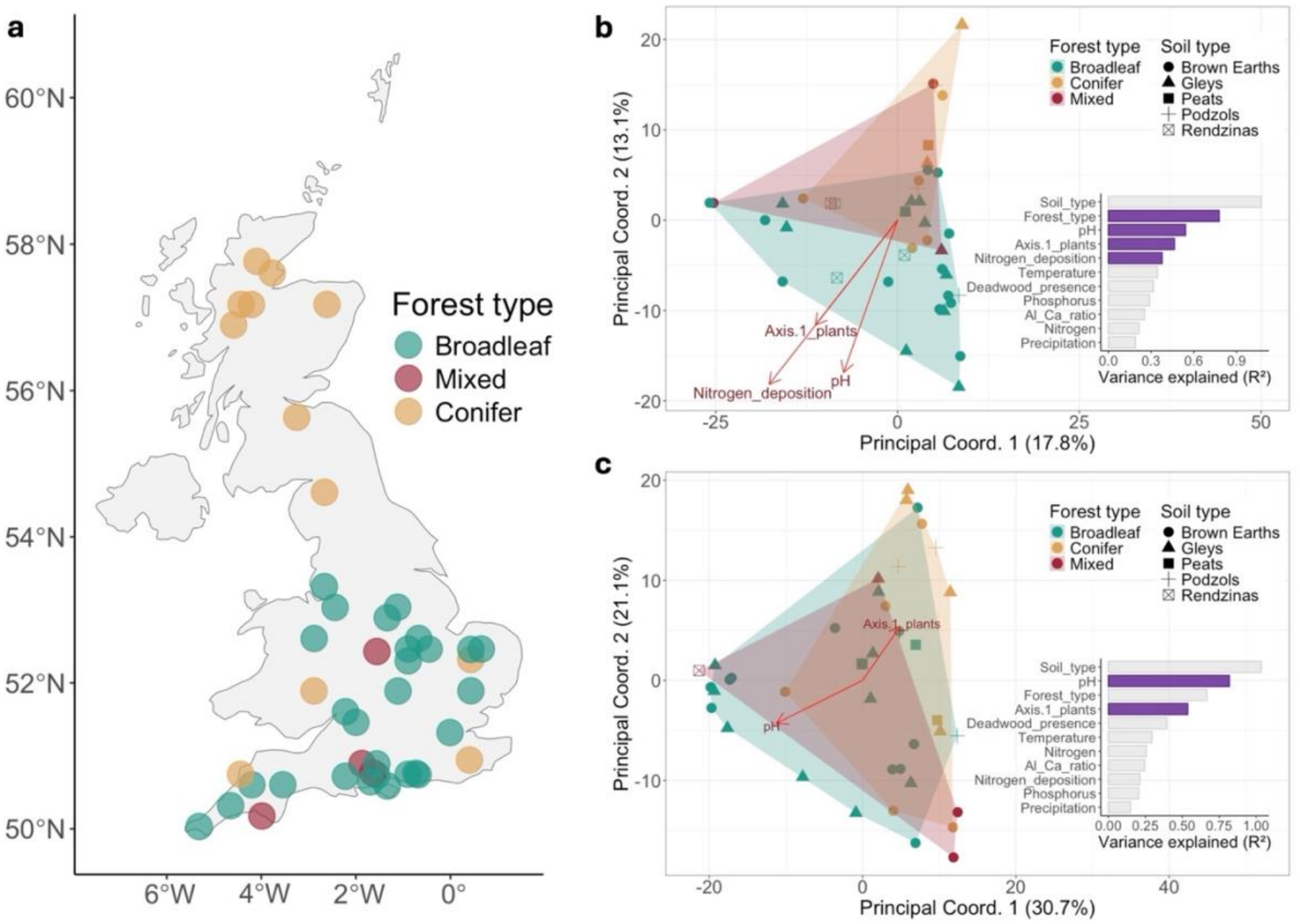
Forest sites and their mycorrhizal fungal composition. Geographical location (**a**) of broadleaf-dominated (green; *n* = 28), mixed forest (red; *n* = 4) and conifer-dominated (yellow; *n* = 12) forest sites. Mycorrhizal fungal communities at each forest site are characterised by subsampling 100 iterations of 28 roots per forest site and performing two separate principal coordinate analyses (PCoA) for ectomycorrhizal (EcM; **b**) and endomycorrhizal fungi (EndM; **c**). Points identify the average position in ordination space and polygon forms a convex hull around forest types. Inset bar charts indicate the outputs from a distance-based redundancy analysis (db-RDA). Significant correlations with composition are identified by purple bars, translucent bars represent non-significant correlations. Significant continuous variables are displayed on the PCoA and direction of effect is represented as a red arrow.

### Soil sampling

Soil sampling was conducted between September 2022 and February 2024 by Forest Research, UK, following EU ICP Forest protocols (Cools & De Vos, 2020). This methodology aligns with the data submission requirements for the most recent pan-european forest condition assessments (Michel et al., 2025). Briefly, in each forest site one 25 m radius plot was established, within which, five sampling points were randomly selected. At each sampling point, two paired soil cores were collected using different coring devices: C-cores (radius = 2.4 cm, depth = 80 cm) and M-cores (radius = 1 cm, depth = 30 cm), positioned 15 cm apart. Each M-core was divided in the field into an upper (0–15 cm) and lower (15–30 cm) segment (M1–M5 upper & M1–M5 lower, 10 soil samples in total) and sent to the Jodrell Laboratory at the Royal Botanic Gardens, Kew (Richmond, UK) for mycorrhizal root processing. Corresponding C-core soil samples were taken by Dutch soil auger at 0-5, 5-10, 10-20, 20-40 and 40-80 cm soil depth, to measure chemical properties, providing *in situ* measurements of key soil environmental variables at various depths. Soil samples for bulk density estimations were taken at each sampling point at 0-15 and 15-30 cm depth using a cylindrical core of 6 cm diameter and 15 cm length.

### Survey data and ergosterol

As part of the Mycorrhizal Baseline Dataset, we generated high resolution mycorrhizal and plant data alongside a site-level estimate of soil ergosterol concentration (μg/g), as a proxy for fungal biomass (Nylund & Wallander, 1992). Site-level averages were generated by taking a mean ergosterol concentration across all 10 soil samples extracted from the mycorrhizal soil cores (2 depths per M-core). Ergosterol was quantified following standardised methods by Clemmensen et al. (2013) with minor modifications documented in publicly available protocols. Both plant and mycorrhizal survey data were generated at the root-tip (ectomycorrhiza) and root (endomycorrhizas) level, obtained from up to twelve live roots selected from each of the 10 soil samples (upper and lower sections of each M-core) collected in each site. Each root was assessed under a microscope to assign a mycorrhizal type and record morphological traits (e.g. presence of hyphae and rhizomorphs). Individual roots were processed according to different protocols depending on their mycorrhizal type, i.e., whether they were initially classified as ectomycorrhizal (EcM, showing external colonisation of fine root tips and the presence of a fungal mantle) or endomycorrhizal (EndM, putatively endomycorrhizal based on the lack of external colonisation of root tips and presence of new root growth). Endomycorrhizal roots represent a composite category encompassing putatively AM, ErM or orchid mycorrhizal roots, many of which (46.1%) returned no detectable fungal DNA.

### Ectomycorrhizas

DNA from individual ectomycorrhizas was extracted using Extract-N-Amp (Suz et al. 2014, van der Linde et al. 2018) and underwent three separate PCR amplifications targeting: 1) the full fungal ITS region with the primers ITS1F (Gardes & Bruns, 1993) and ITS4 (White et al., 1990), 2) the plant ITS2 region using ITS2F and ITS3R (Chen et al., 2010) and 3) the plant rbcL region using the primers rbcLa-F (Levin et al., 2003) and rbcLr590 (Kress et al., 2009). PCR products were purified using Exonuclease I and FastAP Thermosensitive Alkaline Phosphatase (Thermo Scientific™) and sequenced bidirectionally on an Applied Biosystems 3737xl DNA Analyzer by Azenta Life Sciences (Burlington, MA, USA).

Sanger sequence chromatograms obtained from each individual ectomycorrhiza (EcM root) were processed with MycorrhizaTracer (Brekke et al., 2026) to identify both the mycorrhizal fungus and the plant host. Plant and fungal sequences were classified using the UNITE_v9 reference database (Abarenkov et al., 2024). Plant sequences were identified using both ITS2 and rbcL loci when possible. Because the rbcL rarely provides sufficient resolution for consistent species-level discrimination (CBOL Plant Working Group 1 et al., 2009; Dong et al., 2014; Kress & Erickson, 2007; Newmaster et al., 2006), plant taxonomy was standardised to genus level for all samples, regardless of marker used. This approach ensured consistency across loci and avoided uneven taxonomic resolution among plant taxa.

### Endomycorrhizas

DNA from individual EndM roots was extracted using a DNeasy 96 Plant Kit (Qiagen, Hilden) following manufacturer instructions. Given that multiple taxa can colonise the same root, we used high-throughput PacBio DNA sequencing after PCR amplification with the eukaryotic primers NS1B1ngs (Tedersoo et al., 2018) and ITS4ngsUni (Tedersoo & Lindahl, 2016) to simultaneously identify plant and mycorrhizal fungi in each root. The PCR products were purified with AMPure beads and sent to Azenta Life Sciences (Burlington, MA, USA) for equimolar pooling, and were sequenced using the PacBio SequelIIe (Instrument Control Software v10.1) and Revio (Instrument Control Software v13.3) platforms. Circular Consensus Sequencing (CCS) reads were generated using SMRT Link v13.1 and v25.3, respectively. PacBio sequence data for EndM roots were processed using the Fungal_OTU_PacBio pipeline (available at https://github.com/tom-brekke/Fungal_OTU_PacBio), which initially clusters sequences into OTUs at a 97% similarity threshold and classified these by similarity to reference sequences in the Eukaryome (Tedersoo et al., 2024) and UNITEv9 (Abarenkov et al., 2024) databases. To maintain consistency with taxonomic assignments in EcM plant taxa we also truncated the taxonomy of the EndM plant taxa to genus level.

### Mycorrhizal fungal and plant compositional indices

To characterise community similarity across sites while controlling for variations in the number of roots successfully sampled and sequenced per plot (i.e. effective sampling effort), we employed a root-based resampling approach (see Supplementary materials). For each of the 44 forest sites, we pooled all sequences obtained from the roots of the 10 soil samples per site (5 cores * 2 depths) and randomly selected a total of 28 roots (EcM or EndM). This threshold was chosen to maximise the number of included forest sites while ensuring a sampling depth sufficient to minimise variation between PCoA eigenvalues across the 100 iterations (Figure S1). This procedure was repeated 100 times per site to generate 100 subsampled community iterations, each representing a subset of 28 roots. For each iteration, OTU abundance was calculated as the frequency of occurrence across the selected roots.

To quantify pairwise distances among all resulting community subsets (*n* = 4,400 community subsets) we constructed three separate Morisita–Horn dissimilarity matrices for EcM fungi, EndM fungi and plants using the *vegan* package in R (Oksanen et al., 2024). The Morisita–Horn index emphasizes shared OTUs and down-weights rare taxa, minimizing the risk of Type I errors from transient species and highlighting dominant taxa likely shaping ecosystem functions. Because EcM and EndM fungi were processed using distinct sequencing protocols, combining them within a single ordination was not analytically appropriate, hence separate dissimilarity matrices were constructed for each fungal group. ErM fungi were not detected in sufficient sites to support independent ordination analyses, and therefore, were retained within the broader EndM compositional index, which captures the dominant axes of compositional variation across all putatively EndM roots. Nevertheless, as ErM and AM fungi differ substantially in their contribution to soil organic carbon dynamics, we repeated ordination after removal of ErM OTUs to construct sensitivity analyses which assessed the extent to which the EndM compositional signals were driven specifically by the AM community. For plants, despite EcM and EndM roots being processed using different protocols, both approaches yielded a single plant OTU per root. Therefore, we pooled all plant IDs across root type to generate a single plant dissimilarity matrix across our samples, allowing us to characterise plant community composition consistently across all sites regardless of the mycorrhizal type of the sampled root.

Following previous methods (Anthony et al., 2022, 2024; Barber et al. 2026), we generated three continuous measures of composition, including a single separate compositional measure for EcM fungi, EndM fungi and plants for downstream analyses. First, we ran a principal coordinate analysis (PCoA) across each taxonomic group and extracted the first principal coordinate axes to represent community variation along the most dominant compositional gradient (for EcM, EndM and plant composition independently). Along each compositional axis, a single site was represented by 100 eigenvalues, reflecting each of the 100 subsets of 28 randomly selected roots in the distance matrix. Therefore, for each forest site, we calculated the mean composition value along each axis by averaging across all eigenvalues.

To assess whether the factors affecting the relationship between mycorrhizal composition and soil carbon varied across forest types, we repeated our ordination steps using two site-level subsets, broadleaf and mixed forests (n = 32) and conifer forests (n = 12). Forest type was assigned by vegetation surveyors and mixed forests were grouped with broadleaf forests based on clustering in our PCoA coordinates. For both subsets, we extracted the first principal coordinate axes as compositional variables for EcM fungi, EndM fungi and plants. After all ordination steps had been conducted, we produced a total of nine compositional axes. That is, a single compositional variable for EcM fungi, EndM fungi and plants generated first by pooling all sequence data across all sites, and then repeating that process for both forest subsets i) broadleaf or mixed forests, and ii) conifer forests.

### Environmental variables

#### Soil chemistry

For each forest site, we extracted seven *in-situ* physicochemical measurements from the NFI+ BioSoil soil survey dataset, including elemental composition (total carbon, total nitrogen, phosphorus, exchangeable aluminium and calcium), pH and bulk density. Soil carbon stocks (t C ha⁻¹) were calculated using a standard equation (e.g. Bernoux et al., 2002; Guo & Gifford, 2002; Peng et al., 2020; Cools & De Vos, 2020):

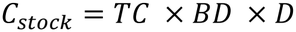

where: *C_stock_* = soil carbon stock (t C ha⁻¹); *TC* = total carbon concentration (%); *BD* = bulk density without stones (g cm⁻³); *D* = soil depth (cm). Nitrogen stocks were calculated using the same formula. Soil chemistry variables were measured at depths of 0-5, 5-10, 10-20, 20-40 and 40-80 cm. Therefore, to maintain consistency with the mycorrhizal data and bulk density measurements, we estimated concentrations at 0–15 cm (Upper) and 15–30 cm (Lower) from each of the five cores (see Supplementary Materials). Site-level measures were then estimated by averaging across all 10 measurements per plot. From these measurements, we retained five soil chemistry variables for downstream analyses: soil carbon stocks, nitrogen stocks, phosphorous concentration, pH and the molar aluminium to calcium (Al:Ca) ratio. The molar Al:Ca ratio was calculated by dividing each element’s mass concentration (mg kg-1) by its atomic mass (Al: 26.98 g mol-1, Ca: 40.08 g mol -1) prior to calculation. In addition, a broad soil type classification for each forest site was assigned according to the Forestry Commission soil classification system (Pyatt et al., 2001).

#### Vegetation

We compiled forest type, plant-composition and deadwood presence for each forest site. Forest type was extracted from the NFI+ BioSoil soil survey dataset and was initially defined by above-ground vegetation surveys conducted by the NCEA programme following methods described in Vanguelova et al. (2013). A continuous measure of plant composition was derived for each site from our root sequencing data, by taking the position of each site along the first principal coordinate axis generated from our plant community PCoA in the ordination steps. Deadwood data was obtained from the BioSoils project (Vanguelova et al., 2013), based on surveys conducted in 2006 at the same forest sites. Due to zero inflation in the raw data, deadwood presence was recorded as the presence or absence of any coarse deadwood > 10 cm diameter, regardless of decay class or volume. Although there is a temporal mismatch between these deadwood records and the mycorrhizal data, deadwood accumulation in forests is a slow and cumulative process, with coarse woody debris persisting across decadal timescales (Harmon et al., 1986). Presence or absence of deadwood at a site is therefore likely to reflect a relatively stable structural characteristic of the forest rather than a rapidly changing condition, partially mitigating concerns about temporal misalignment. Nevertheless, associations involving deadwood should be interpreted with caution.

#### Atmospheric variables

Using approximated centroid coordinates for each forest site, we extracted mean annual temperature and mean annual precipitation from the CHELSA bioclim dataset v2.1 (Karger et al., 2017). The CHELSA bioclim dataset contains global estimates of average monthly mean temperatures and precipitation at 0.5 arc minutes (approx. 0.5 km^2^) based on long-term monthly averages between 1981 and 2010. Nitrogen deposition data were extracted from a raster generated from estimated dry and wet nitrogen deposition for the UK, averaged across all measurements between 2020 and 2022 (Levy et al., 2024). The raster provides average NOx and NHx deposition at 1km x 1km grid cells which were summed to estimate total nitrogen deposition. Total nitrogen deposition was selected as our primary variable as it represents the overall reactive nitrogen input into the forest system, integrating both oxidised and reduced nitrogen fractions that collectively drive soil acidification, nutrient enrichments and shifts in the microbial community (Bobbink et al., 2010; van der Linde et al., 2018). To assess the sensitivity of our results to the choice of deposition variable, we repeated all analyses using dry nitrogen deposition only and results were found to be consistent.

### Statistical analysis

#### Above and below-ground drivers of community composition

We first conducted a distance-based redundancy analysis (db-RDA; Oksanen et al. 2024) including all 11 environmental variables other than carbon stocks as predictor variables. This multivariate approach allowed us to test the relative importance of each variable in shaping community patterns, while accommodating non-Euclidean dissimilarities such as Morisita–Horn, and accounting for spatial structure by including site coordinates as conditioned variables. A db-RDA was conducted separately for EcM and EndM fungi across all three forest-type groups i) all forests (*n* = 44), ii) broadleaf and mixed forests (*n* = 32) and iii) conifer forests (*n* = 12). To reduce heteroscedasticity and to aid comparison of effect sizes, we log-transformed all continuous variables and scaled all continuous variables by their standard deviation prior to analysis.

#### Direct and indirect drivers of below-ground carbon stocks

To identify direct and indirect pathways leading to variation in soil carbon stocks, we constructed a structural equation model (SEM) using the piecewiseSEM package in R (Lefcheck, 2016). The SEM was generated from three underlying models; a single GAMM assessing how soil chemistry, vegetation, atmospheric and mycorrhizal variables effect soil carbon and, two upstream generalised linear effect models which separately quantified the effects of environmental variables on EcM and EndM composition. As the primary focus was to assess the association between mycorrhizal composition and carbon, we did not include pathways linking mycorrhizal composition on other soil chemistry, environmental or vegetation variables. The SEM was only fitted to our largest data subset which included all forest types, as this was the only group with sufficient sample size to support all variables in the analysis.

To assess the association between mycorrhizal composition and soil carbon stocks, we constructed a generalised additive mixed model (GAMM) using the *mgcv* package in R (Wood, 2011), with REML estimation. We initially included all environmental variables, alongside soil ergosterol concentration and both mycorrhizal composition axes, with soil carbon stocks as the response variable. For many of the environmental covariates, particularly soil chemistry variables, inclusion was designed to account for co-variation in fine-scale soil conditions rather than test direct relationships with soil carbon. By constructing the model this way, the association between mycorrhizal components and carbon stocks can be inferred independently of confounding environmental conditions. For similar reasons, we included forest type and soil type as random intercepts via penalised random effect smooths (bs = “re”) to control for the distinct mycorrhizal communities typically associated with broadleaf and conifer forests (Rosinger et al., 2018, van der Linde et al. 2018) as well as differences driven by broad edaphic conditions (Oehl et al., 2010). Finally, we also included a 2-dimensional penalised spatial smooth using site coordinates to control for broad-scale geographic trends in soil carbon and species turn-over across the study region (k = 10). The inclusion of this spatial term allowed the model to account for unmeasured spatially structured variation while estimating the associations between carbon stocks and the other covariates.

Initially, we observed high multicollinearity (VIFs > 10) between climatic variables and the spatial smoothing term, requiring one of these to be removed from our models. As climatic effects on carbon stocks were not our primary focus, we retained the spatial smooth parameter and omitted climatic variables from our main model. This was appropriate because the spatial smooth already captures variation in carbon stocks associated with broad climatic gradients due to the strong collinearity between geography, soil type and climate in the UK (e.g. north-south gradients in mean annual temperature). We tested for non-linear relationships between carbon and mycorrhizal composition by adjusting spline terms for both mycorrhizal axes (i.e. k = 5, k = 10 and k = 20). Nonlinearity of the compositional indices did not improve the model fit hence, linear terms were retained for interpretive simplicity. All variables other than the geographical smoother term, were fitted as linear terms. To address potential overfitting given the ratio of predictors to sites, we enabled additional shrinkage penalties on all model terms, including parametric fixed effects, using the select=TRUE argument. This approach extends REML penalisation to unpenalised terms, allowing uninformative predictors to be shrunk toward zero during fitting and providing a form of automatic, data-driven variable selection across the full model (Marra & Wood, 2011). Results were unchanged when we repeated the analysis including climatic variables instead of the spatial smoother (Figure S2), or when we ran models using an EndM compositional axis which did not include ErM OTUs (Figure S3).

To assess whether our findings were consistent within forest types, we repeated our analysis using data subsets where sites were split according to forest type (broadleaf and mixed forests vs conifer sites). Because the conifer forest subset contained fewer sites (n = 12), we had to simplify the models further by removing the spatial smoother and only including soil chemistry co-variates alongside plant, EcM and EndM fungal composition.

To examine how the soil, vegetation and external environment may effect soil carbon by shaping communities along the major axes of variation, we constructed two separate multivariate linear mixed-effects models using the glmmTMB package in R. Models included either EcM or EndM fungal composition axes (derived from coordinate axis 1 from respective PCoAs) as response variables, with all environmental variables except carbon stocks as predictors, and forest type and soil type as random intercepts. Carbon stocks were excluded from these models because we modelled them as a response variable to mycorrhizal composition in subsequent analyses and could not also treat them as predictors. Moran’s I tests indicated no detectable spatial autocorrelation in either model, so we did not explicitly account for spatial structure. Both models (EcM and EndM) were also run across all three forest-type groups, with the compositional response variable matching PCoAs of each data subset, respectively. However, both the EcM and EndM models failed to converge in the conifer forest subset due to low sample size (*n* = 12). Given this constraint, we only report compositional model results from our all-forest and broadleaf and mixed forest groups. Moran’s I analysis indicated that models did not display spatial autocorrelation, and variance inflation factors were acceptable (VIFs < 10).

#### Fungal species linked to high carbon stocks

To identify fungi associated with carbon-linked mycorrhizal communities, we isolated the component of below-ground carbon stocks which were best explained by mycorrhizal composition by predicting carbon stocks, as a function of mycorrhizal composition alone (as derived from coordinate axis 1 from earlier PCoA). Using models constructed to assess the direct drivers of variation in soil carbon, we predicted soil carbon stocks across the observed range of EcM and EndM compositional axes. To ensure that variation in predicted carbon reflected changes in mycorrhizal composition alone, all other environmental, soil chemistry, vegetation, and spatial covariates were held constant at their mean values. This approach isolates the component of carbon variation attributable to mycorrhizal community composition after accounting for environmental heterogeneity. We then quantified associations between predicted carbon values and individual fungal taxa by calculating Pearson’s correlation coefficients between the predicted carbon stocks and the relative abundances of dominant EcM and EndM species across sites. Analyses were conducted separately for broadleaf and mixed forests and for conifer forest subsets.

## Results

### Plant composition

We analysed data from 44 forest sites spanning England and Scotland (Fig. 1a), including broadleaf-dominated and mixed (n = 32) and conifer-dominated forests (n = 12), sampled *in situ* across their ranges of British environmental conditions, including soil carbon stocks measured at 30 cm depth (mean = 153.3 t C ha⁻¹, sd = 93.3 t C ha⁻¹). Across sites, 3,791 mycorrhizal roots were selected, of which 1,913 were classified as EcM roots and 1,878 were classified as EndM roots. Across mycorrhizal types, we sampled and identified through DNA sequencing roots from 38 plant host genera, the most dominant being *Fagus* (EcM, *n* = 583 roots), followed by *Fraxinus* (AM, *n =* 343), *Quercus* (EcM, *n* = 209*), Acer* (AM; *n =* 161), *Picea* (EcM, n = 90) and *Pinus* (EcM, *n* = 69).

### Mycorrhizal composition

Through DNA sequencing, we identified 492 mycorrhizal fungal OTUs from 1,913 individual ectomycorrhizas, from which 352 were identified as EcM fungi. These included 262 basidiomycetes (74.5%) and 90 ascomycetes (25.5%). Overall, 21.3% of the EcM fungi were *Russulaceae,* with *Lactarius* and *Russula* accounting for 13.3% and 16.7% of all EcM occurrences, respectively. The next most dominant genera were *Cenococcum* and *Hyaloscypha*, accounting for approximately 9.1% and 7.4% of all EcM fungal occurrences, respectively. In terms of species-level dominance *Lactarius subdulcis* (SH0961123.10FU; 8.3%) was the most dominant, followed by *Cenococcum geophilum* (SH0999694.10FU; 8.0%) and *Hyaloscypha finlandica* (SH0897504.10FU; 7.4%). However, *C. geophilum* occurred in a greater number of sites (*n* = 18) than *L. subdulcis* (*n* = 11).

Of the successfully sequenced EndM roots, 46.1% (*n* = 569) were uncolonised based on our DNA results (DNA from EndM fungi was not detected). Among colonised roots, we identified 114 AM and 26 ErM fungal OTUs. The AM fungal community was overwhelmingly composed of Glomeromycota (108 OTUs), which was dominated by the family Glomeraceae (73.1%; *n* = 79). The three most abundant AM OTUs belonged to Glomeraceae, *Glomeraceae_*gen17 sp.05 (185 occurrences), *Glomeraceae_gen* sp.04 (117 occurrences), and *Nanoglomus* sp.07 (95 occurrences). Six Mucoromycotina OTUs were detected and occurred 37 times in total. The ErM OTUs were represented by four genera (*Hyaloscypha*, *Pezoloma*, *Oidiodendron* and *Sarocladium*), with *H. variabilis* sp.06 (77 occurrences) and *H. variabilis* sp.09 (37 occurrences) being the most dominant across sites.

Community composition was assessed for all 44 sites using Morisita-Horn dissimilarity and PCoA. For EcM fungi, the first principal axis captured 17.8% of the compositional variation, whereas the corresponding axis for EndM fungi explained 30.7% of the total variation. When we assessed the relationship between EcM composition in a multivariate db-RDA across the 44 forest sites, we found that the eleven selected variables (i.e. soil chemistry, vegetation and atmospheric; see Methods) accounted for 42.0% of the total variation in EcM composition (Fig. 1b). Three variables had a significant effect on EcM community composition, with forest type explaining most variation (SSQ = 0.779, *p* = 0.025), followed by soil pH (SSQ = 0.542. *p* = 0.003), and plant composition (SSQ = 0.465, *p* = 0.015). Nitrogen deposition was marginally insignificant (SSQ = 0.377, *p* = 0.064). Results were broadly similar for EndM fungal composition, where environmental variables accounted for 40.7% of the total variation. However, in this case, forest type and nitrogen deposition were insignificant. Soil pH had the strongest relationship with EndM composition (SSQ = 0.820, *p* = 0.004) followed by plant composition (SSQ = 0.538, *p* = 0.028) (Fig. 1c).

### Drivers of carbon stocks

Outputs from the GAMM, assessing the drivers of soil carbon stocks using data across all forest sites (*n* = 44), indicated a significant relationship with ergosterol concentration in soil (estimate = 0.09, p-val = 0.046; Fig. 2a) as well as with both mycorrhizal compositional axes (EcM fungal composition estimate = 0.08, p-val = 0.036; EndM fungal composition estimate = 0.16, p-val = 0.002), nitrogen stocks (estimate = 0.48, p-val < 0.001), soil pH (estimate = 0.20, p-val < 0.001) and deadwood presence (estimate = -0.26, p-val = 0.002). Plant composition and nitrogen deposition were not significantly associated with below-ground carbon stocks. EndM composition remained a significant predictor of below ground carbon stocks after the removal of ErM OTUs from the ordination (Figure S3). Additional GAMMs run separately across broadleaf and mixed forests, and conifer-dominated forest groups also showed that EcM and EndM fungal composition were significant drivers of below-ground carbon stocks in both forest types together with soil pH and nitrogen stocks (Fig. 2b & c). Alongside these consistent predictors, in broadleaf and mixed forests we also found that the presence of deadwood was negatively associated with soil carbon stocks, whereas the aluminium-calcium ratio showed a significant positive relationship.

**Figure 2:**
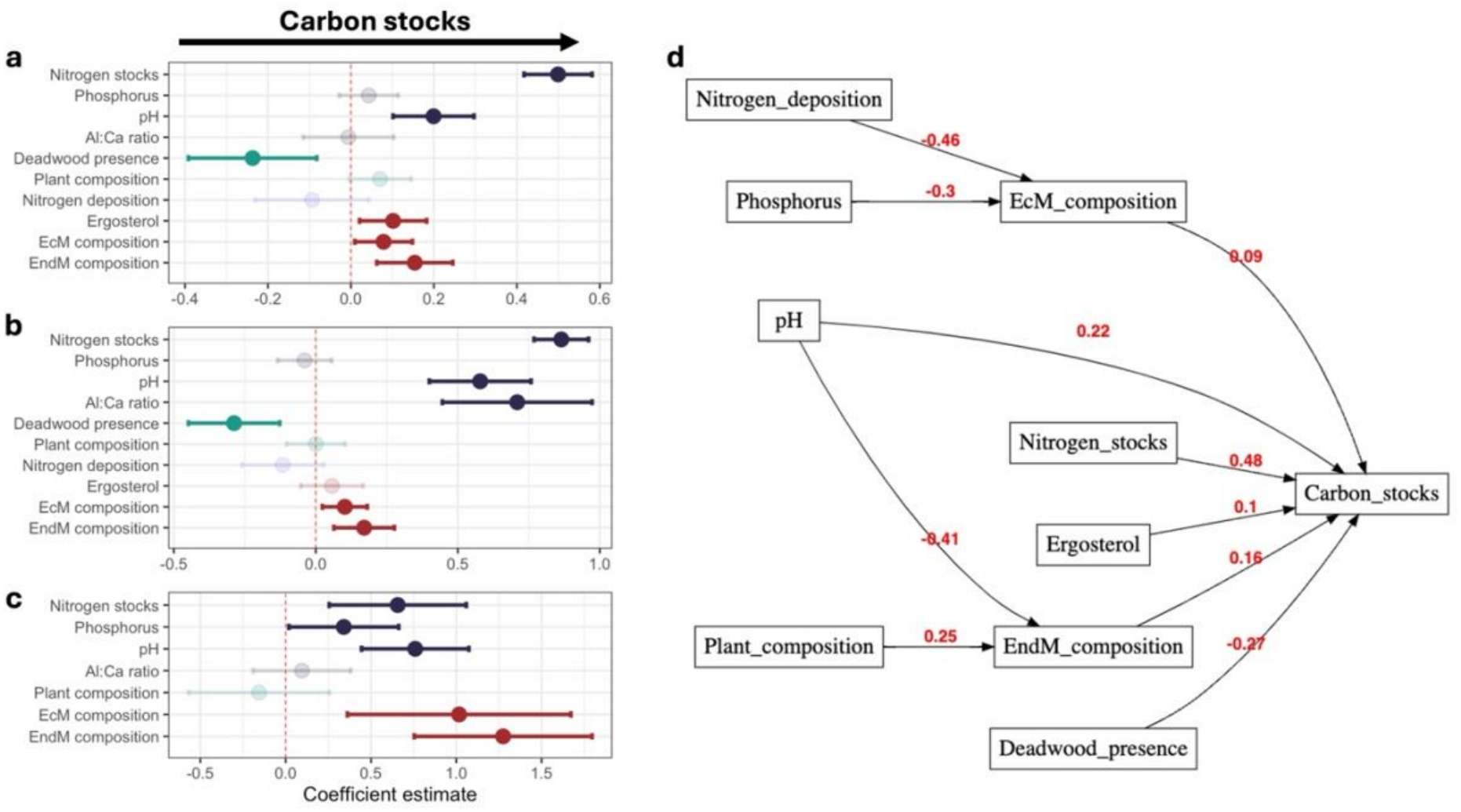
Drivers of below-ground carbon stocks in forests. Outputs from spatially explicit generalised additive mixed models (GAMM) assessing the effect of soil chemistry (dark blue), environmental (teal) and mycorrhizal variables (red) on below-ground carbon stocks across (a) all forest sites (n=44), (b), broadleaf and mixed forest (n = 32) and (c) conifer forest sites (n = 12). Points and error bars indicate coefficient estimates and 95% confidence intervals respectively. Horizontal arrow labelled “Carbon stocks” is included as a visual guide to aid interpretation, indicating the direction and magnitude of association between coefficient estimate and below-ground carbon stocks (rightward = positive relationship; leftward = negative relationship). All variables except nitrogen deposition and plant and fungal composition were log-transformed prior to analysis, and all variables have been scaled by their standard deviation to aid comparison. Composition is derived from PCoA 1 of plant, EcM fungal and EndM fungal PCoAs (see Methods; Fig. 1). Significant relationships (p < 0.05) are identified by coloured bars and insignificant model estimates are translucent. (d) SEM is derived from underlying GAMM and linear mixed effects models (see Methods). Arrows indicate significant paths, and the weight of the relationship is annotated in red. Positive relationships between compositional axes and carbon stocks indicate that communities with higher PCoA axis 1 values were associated with higher soil carbon stocks, after accounting for confounding soil chemistry, atmospheric and vegetation variables. Positive relationships between environmental drivers and compositional axes indicates that these variables favour the assembly of mycorrhizal community compositions observed at higher-carbon sites, and vice-versa.

Soil carbon increased along the primary compositional gradient (PCoA axis) (Fig. 2a-d, Figure S2), meaning that after accounting for the effects of confounding environmental variables, mycorrhizal fungal communities at the higher end of the axis were associated with higher soil carbon stocks. Therefore, environmental variables positively correlated with the compositional axes were associated with shifts in mycorrhizal communities towards those associated with higher carbon stocks. Reflecting underlying linear mixed effects models (Figure S4), our structural equation model (SEM) illustrates that increased nitrogen deposition and soil phosphorus were negatively correlated with EcM community assemblages associated with high carbon, while increasing soil pH was negatively correlated with carbon-associated EndM fungal compositions. Comparatively, high plant composition values (i.e. vegetation with more EcM plant species, Figure S5) were positively related to EndM compositions associated with high carbon. Results were similar when we repeated this analysis with the broadleaf and mixed forest subsets of sites.

### Soil carbon patterns across mycorrhizal community composition

Soil carbon varied systematically with mycorrhizal community composition, independent of soil chemistry, atmospheric and vegetation covariates. In both coniferous and broadleaf forests, communities formed three main clusters, with the largest cluster occurring in regions associated with higher predicted soil carbon values (Fig. 3a,b).

**Figure 3.**
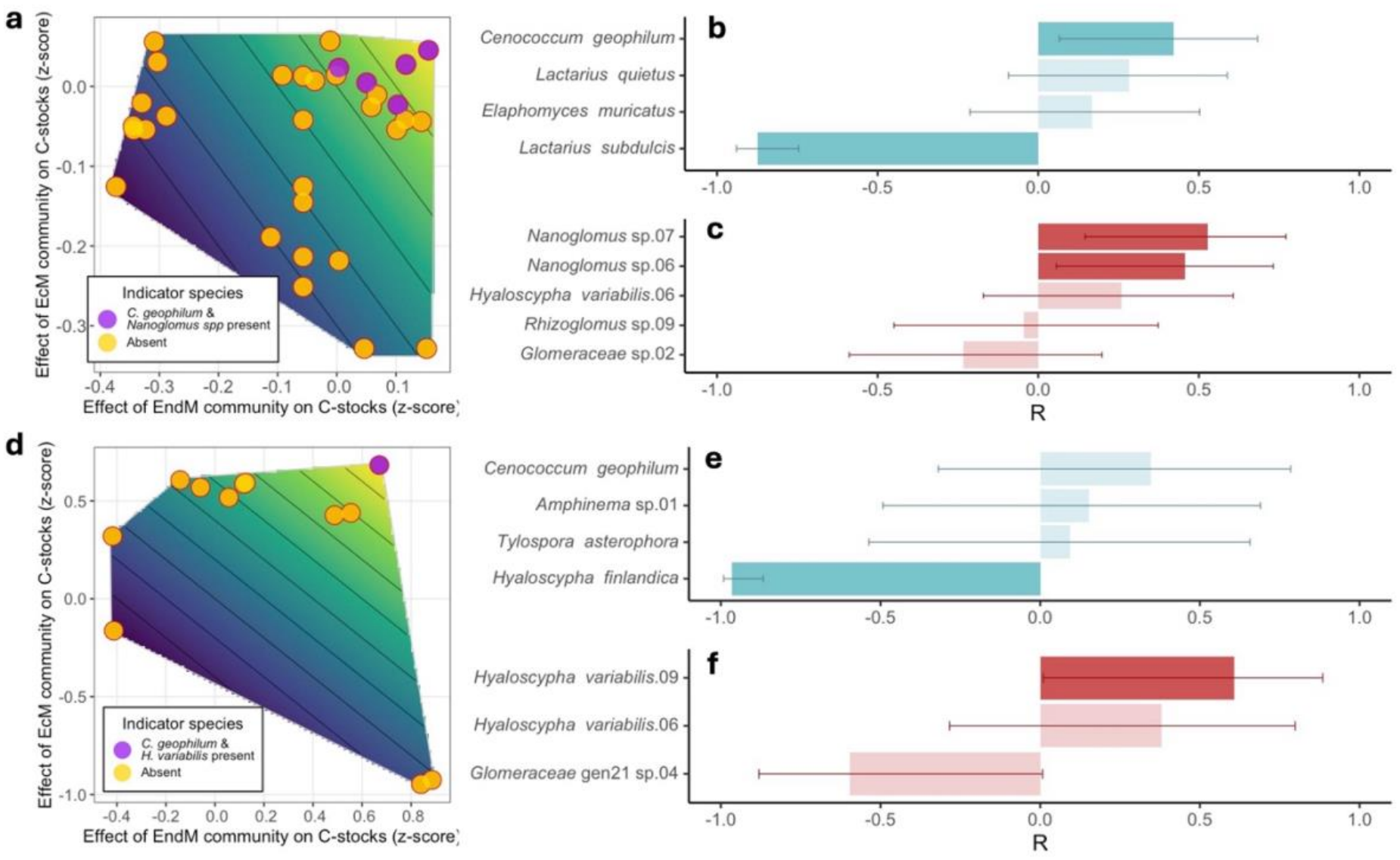
Predicted effect of mycorrhizal composition on soil carbon stocks. Soil carbon predicted by EcM and EndM composition for broadleaf and mixed forest sites (**a**; *n* = 32) and conifer forest sites (**d**; *n* = 12). Background colour represents the summed model predictions of the effect of EcM (y-axis) and EndM (x-axis) composition on soil carbon stocks, such that colour reflects the combined predicted effect on soil carbon. Points indicate the position of each forest site based on its EcM and EndM model-predicted carbon values, and point colour denotes the presence of taxa with notable associations with high carbon stocks. Panels (**b**) and (**c**) show Pearson’s correlation coefficients (R) between predicted soil carbon values and the relative abundances of dominant EcM (pale blue bars) and EndM (red bars) taxa in broadleaf and mixed forests, while panels (**e**) and (**f**) show the same relationships for conifer forests. Significant correlations are indicated by coloured bars; error bars represent 95% confidence intervals.

Correlation analyses revealed that the relative abundances of several fungal species were associated with model-predicted soil carbon (i.e. variation in carbon attributable to differences in mycorrhizal composition rather than environmental influences). *Cenococcum geophilum* (EcM - SH0999694.10FU) showed the strongest positive correlation with higher model predicted carbon values in both broadleaf and mixed forests (Fig. 3c; R = 0.43, p = 0.020), and conifer forests (Fig. 3d; R = 0.34, p = 0.29). Although this relationship was not statistically significant in conifer forests, *C. geophilum* occurred only in communities associated with higher predicted carbon values along the EcM compositional axis. In broadleaf and mixed forests, predicted carbon values were also positively associated with the relative abundances of two *Nanoglomus* OTUs (EndM, AM; *Nanoglomus* sp.06 R = 0.45, p = 0.029; *Nanoglomus* sp.07 R =0.52 p = 0.010) and negatively associated with *Lactarius subdulcis* (EcM - SH0961123.10FU; R = -0.86, p <0.001). In conifer forests, we found that *H. variabilis* sp.09 (ErM) was positively associated with model-predicted carbon values (R = 0.606, p = 0.048), whereas negative correlations were observed for *Glomeraceae* gen21 sp.04 (AM; R = -0.62, p = 0.041) and *H. finlandica* (EcM - SH0897504.10FU; R = -0.98; p < 0.001).

## Discussion

Using a unique, national scale dataset of root-associated fungi encompassing both ectomycorrhizas (EcM) and endomycorrhizas (EndM) across different forest types, we demonstrated that broad-scale environmental gradients exert strong and directional influences on mycorrhizal community composition across England and Scotland, which subsequently influence soil carbon stocks. Nitrogen deposition, soil pH, plant composition and soil phosphorus availability emerged as the dominant predictors of community composition across all forest types, consistent with long-standing evidence that local environmental conditions act as powerful ecological filters on root-associated fungal communities (Cox et al., 2010; Suz et al., 2014; Tedersoo et al., 2012; van der Linde et al., 2018; Vasco-Palacios et al., 2020; Weber et al., 2019). However, our results go further by identifying a strong relationship between changes to mycorrhizal composition and below-ground carbon stocks that remains robust across gradients of soil chemistry, vegetation, and latitude (Fig. 2). By isolating the component of carbon variation associated with community composition, we reveal that key taxa spanning arbuscular, ericoid and ectomycorrhizal functional groups show disproportionately strong associations with soil carbon storage. These taxa differ markedly in their mycelial production strategies, necromass turnover rates and investment in recalcitrant cell-wall compounds (Agerer, 2001, 2006; Fernandez et al., 2013, 2016), providing a functional basis for the compositional signal observed.

Thus far, studies which have linked below ground carbon stocks to mycorrhizal community composition through root-focused sampling have been conducted across small spatial scales (e.g. Barber et al., 2026). Nevertheless, our results broadly support findings from Barber et al. (2026), confirming that EcM composition is central to soil carbon storage and extend this result over a broader, national-scale analysis. Similarly, our findings support studies at broader spatial scales which have associated variation in EcM communities linked with both soil (Andrew et al., 2018; Anthony et al., 2024) and plant carbon stocks (Anthony et al., 2022). However, by sampling roots directly, rather than relying on bulk soil eDNA, fruitbody production or plant host mycorrhizal types (e.g. Averill et al., 2014), we detected the full suite of fungi in active symbiosis with their host plants, allowing us to identify key mycorrhizal taxa associated with higher carbon storage.

Plant and fungal communities often co-vary across biogeographical regions (Andrew et al. 2018) and plants are known to shape fungal communities through specific plant–fungal associations (van der Linde et al., 2018), but may correlate with soil carbon through independent mechanisms (e.g. Angst et al. 2019; Wallwork et al. 2022). Therefore, the association between mycorrhizal community composition and higher soil carbon in our models could simply reflect variation in host-plant composition. However, if plant composition were driving the pattern, we would expect either a direct relationship between plant composition and carbon in our models, or mycorrhizal composition to exhibit clear latitudinal structure that reflects host turnover, neither of which is observed (Fig. 2, Figure S6). Indeed, in our analyses, the strongest correlates of high-carbon sites were generalist EcM fungi and AM lineages (Figure 3) which typically exhibit lower host-plant specificity (Smith & Read, 2008). Instead, increasing nitrogen deposition, soil phosphorus and pH were correlated with shifts in fungal community composition, towards those associated with lower soil carbon stocks, reflecting a relative reduction in the presence or abundance of taxa associated with long-term carbon accrual. Together, these results indicate that soil carbon in forest systems is affected by environmental filters driving reorganisation of entire sets of functional strategies and not simply host-plant differences.

Commonly in observational studies, indicator species analyses are used to correlate a single independent variable like carbon, to the presence or abundance of different taxa, without accounting for the abiotic environment (e.g. Barber et al., 2026; McPherson et al., 2024; van der Linde et al., 2018). While these analyses can effectively screen soil conditions based on community assembly, they cannot disentangle biological associations from confounding environmental drivers. For example, this can mean that species which favour acidic, organic-rich or nutrient-poor conditions may appear to be associated with higher carbon stocks simply because those same environmental conditions independently promote carbon accumulation. However, in our study we explicitly account for soil pH, nitrogen stocks, phosphorus and the Al:Ca ratio in our carbon models. Therefore, the component of carbon stock variation attributed to mycorrhizal community composition represents the association remaining after these confounding gradients have been accounted for. As such, taxa with strong associations to model-predicted carbon are not as straightforwardly explained by the environmental gradients captured in our models. Nonetheless, unmeasured environmental variation may still contribute to the patterns observed.

In our sample, high abundances of *Cenococcum geophilum* tend to represent mycorrhizal assemblages that predict elevated soil carbon stocks after accounting for other environmental factors (Fig. 3). At smaller experimental scales, *C. geophilum* abundance has been positively correlated with soil organic carbon (SOC; Clemmensen et al. 2015), a relationship thought to be driven by its production of heavily melanised hyphae and long-lived sclerotia (Fernandez et al., 2016; LoBuglio, 1999; Pigott, 1982). Thick hyphal walls and melanin-rich tissues strongly resist decomposition (Fernandez et al., 2016), resulting in necromass turnover rates up to ten times slower than those of hyaline EcM fungi (Fernandez et al., 2013; Fernandez & Koide, 2014). Together, these findings position *C. geophilum* as a key structural contributor to long-term soil carbon storage, providing a mechanistic link between EcM community composition and the persistence of below-ground carbon pools across broad environmental gradients. This is partially reflected in the relationship between total soil fungal biomass and soil carbon in our models, reinforcing the important role of abundant hyphal networks in below-ground carbon storage.

By contrast, in soils where nitrogen deposition was high and lower levels of carbon were predicted by the EcM community, *C. geophilum* was largely absent, and communities were dominated by either *Hyaloscypha finlandica* or *Lactarius subdulcis* (Fig. 3), consistent with previously reported declines of *C. geophilum* biomass under elevated nitrogen availability (Fernandez & Kennedy, 2025; Forsmark et al., 2024). This transition reflects reduced plant reliance on slow-growing, carbon-demanding fungi under high nitrogen availability, and a competitive advantage of fungi with lower carbon requirements that can exploit abundant inorganic nitrogen efficiently (Clemmensen & Michelsen, 2006; Forsmark et al., 2024; McCormack et al., 2017; Pena et al., 2013). Unlike *C. geophilum*, which invests heavily in melanised, persistent hyphae (Fernandez et al., 2013; Fernandez & Koide, 2014) and provides consistent nutrient delivery under nutrient-limited conditions, the nitrophilic species that replace it have lower hyphal investment (Figure S7; Agerer 2001, 2006) and produce faster degrading necromass (Fernandez et al., 2013, 2016). *Lactarius subdulcis* in particular exhibits oxidative enzyme activity that accelerates nutrient mineralization and decomposition of SOM (Courty et al., 2008; Rineau et al., 2010). Together, these patterns suggest high nitrogen loads can lead to fungal community shifts characterised by faster resource turnover and reduced investment in traits associated with long-term carbon persistence. While broad-scale surveys have reported increases in certain soil carbon pools under nitrogen deposition (e.g. Willard et al., 2026), our results suggest that such gains may be offset or undermined by this concurrent biological reorganization, as nitrogen-driven changes in mycorrhizal assemblages shift communities away from functional strategies that support long-term carbon accrual, potentially reducing the capacity of forest soils to sequester carbon even where short-term geochemical stabilization increases.

Beyond EcM fungi, our results show that shifts in EndM guilds are also associated with variation in predicted soil carbon, a relationship rarely examined in large-scale observational studies. In particular, the distribution of AM fungi varied along the soil pH gradient, with *Nanoglomus* spp. declining in abundance as pH increases, but representing communities that exhibit higher levels of predicted soil carbon, consistent with a shift from carbon-stabilising to carbon-cycling AM strategies. One potential mechanism for this stabilization is the production of persistent fungal-derived organic matter which promotes soil aggregation and physically protects organic carbon from microbial decomposition (Ao et al., 2025; Rillig & Mummey, 2006), while potentially contributing to aluminium immobilisation under acidic conditions (Son et al., 2024). These processes have historically been attributed to glomalin-related soil proteins (GRSP), the biochemical nature of such substances remains a subject of debate (Irving et al., 2021). Nevertheless, the decline of *Nanoglomus* spp. at higher pH may reflect a functional trade-off, whereby the high metabolic cost of maintaining extensive hyphal networks or protective exudates which advantageous for aluminium chelation in acidic soils (Son et al., 2024), may become an energetic liability as pH increases. Consequently, the lower prevalence of these taxa in more alkaline conditions may diminish the overall carbon-stabilizing potential of the AM community.

Our results also indicate that specific ErM fungi are important contributors to soil carbon sequestration. Ericoid mycorrhizal (ErM) fungi such as *H. variabilis* with strong phylogenetic affinities with the *Rhizoscyphus ericae* aggregate (Vohnik et al., 2013), are known to dominate nutrient-poor, acidic environments, particularly in peaty soils with abundant ericaceous hosts (Thormann, 2006), but also associate with ectomycorrhizal hosts like *Picea abies* (Hambleton & Sigler, 2005). Although the persistence of *H. variabilis* in Scottish peatland soils may partly explain its strong association with carbon in our models, the inclusion of soil type as a random effect should have reduced this impact and suggests that peatland dwelling is not the sole explanation behind this relationship. ErM fungi produce recalcitrant, melanin-rich hyphae and employ enzymatic systems that mobilise nutrients from soil organic matter, while having a limited capacity to degrade lignin and other complex phenols. Together, these traits may promote the accumulation of stable soil organic matter and contribute to long-term soil carbon storage (Adamczyk et al. 2019; Fernandez et al. 2019; Joanisse et al. 2009; Wang et al. 2021; Ward et al. 2021, 2022). Our findings support previous studies linking ErM abundance and the prevalence of ericaceous shrubs to soil carbon in peatland landscapes (Buttler et al. 2023; Clemmensen et al. 2021; Read and Perez-Moreno 2003). However, it remains unclear whether *H. variabilis* itself has a particularly strong role in promoting soil carbon storage, or whether its apparent importance reflects the broader contribution of ErM fungi to carbon storage, with *H. variabilis* emerging in our models primarily because it is dominant and widespread across our study system.

Our sampling design aimed to specifically target root-associated communities which ensures that the fungi identified are functionally engaged with the host and carbon cycle. Nevertheless, this approach may limit the overall taxonomic breadth observed which may explain why the clearest signals arose from relatively widespread, generalist taxa. Instead, it is unlikely that carbon accrual is governed by the presence or absence of individual mycorrhizal species, but rather by assemblages of taxa sharing particular functional strategies. In addition, while our sites span the representative range of UK atmospheric and soil environmental conditions, they occupy a relatively narrow window on a global scale. Given that fungal community responses to environment can be non-linear (van der Linde et al., 2018), sampling across broader environmental gradients may also reveal different community configurations and carbon associations.

Nonetheless, our results lay the foundation for a coherent pathway linking environmental change to altered mycorrhizal communities and, ultimately, to below-ground carbon storage in temperate forests across England and Scotland. High nitrogen deposition, soil phosphorus enrichment and high soil pH appear to restructure fungal assemblages away from carbon-accruing mycorrhizal taxa, favouring communities with reduced contributions to long-term carbon storage. Importantly, the taxa most strongly associated with higher carbon stocks in our models (*C. geophilum*, *Nanoglomus* spp. and *H. variabilis*) are identifiable through root-tip sequencing, suggesting that monitoring mycorrhizal community composition could provide a valuable, biologically grounded approach to assessing below-ground carbon storage potential in forest soils. Further research at broader spatial scales is now needed to directly link shifts in species composition to functional traits and enzyme activities, particularly to resolve how underlying functional strategies translate into long-term soil carbon stabilisation.

## Acknowledgements

This manuscript and the forest sampling programs analysed are funded by the UK Government. Sites in England were funded through the Department for Environment, Food and Rural Affairs’ Natural Capital and Ecosystem Assessment (NCEA) programme. Sites in Scotland were funded through the Department for Energy Security and Net Zero. The authors acknowledge Research Computing at the James Hutton Institute for providing computational resources and technical support for the “UK’s Crop Diversity Bioinformatics HPC” (BBSRC grants BB/S019669/1 and BB/X019683/1), use of which has contributed to the results reported within this paper.

