## Supplementary Information for "Mycorrhizal contribution to below-ground carbon stocks in forests is mediated by environmental conditions"

***Corresponding author:** t.weeks@kew.org

### Supplementary methods

#### Defining sample effort cut-off for compositional analyses

We characterized the root-associated fungal communities via a principal coordinate analysis (PCoA) and extracted the position along the first principal component axis as our continuous measure of community composition (see Methods). However, as the number of successfully sequenced root tips varied substantially among plots, we implemented a standardized resampling procedure to ensure that differences in effective sampling effort did not bias estimates of community composition. This approach was necessary as the likelihood of sampling rare species is systematically higher in plots which had greater sampling success. Therefore, we defined a minimum number of successfully sampled roots per site as a threshold number required for us to reliably characterise the position of the community in ordination space. This threshold needed to balance two competing priorities: (i) retaining as many forest sites as possible, and (ii) ensuring that subsampled communities provided a stable and reliable representation of underlying compositional structure.

To determine this cut-off, we evaluated how sensitive ordination outcomes were to sampling depth. For each site, we repeatedly subsampled increasing numbers of roots (1, 2, 3, … roots), and for each sampling level generated 100 independent community iterations. For every iteration, we calculated the site’s position along the first axis of a principal coordinates analysis (PCoA) based on Morisita–Horn dissimilarities. We then quantified the standard deviation (SD) of PCoA axis 1 scores across the 100 iterations as a measure of ordination stability at a given sampling depth.

Across sites, the mean SD declined sharply with increasing numbers of roots and reached an asymptote at 28 roots, beyond which additional sampling yielded minimal reductions in variation among iterations (Fig. S1). This pattern indicated that 28 roots were sufficient to stabilise site positions along the dominant compositional gradient, while allowing inclusion of the maximum number of forest sites. We therefore set 28 successfully sequenced roots as the minimum threshold for inclusion and based all subsequent resampling and compositional analyses on subsets of this size.

#### Calculating carbon stocks at standardized depths

Soil chemistry measurements from the NFI+ BioSoil dataset (Vangeulova, 2025) were recorded at five depth intervals: 0–5, 5–10, 10–20, 20–40, and 40–80 cm. Soil chemistry was assumed to be constant within each interval. To align these measurements with the two depths at which bulk density and mycorrhizal data were collected (0–15 cm and 15–30 cm), we first estimated total carbon percentage for each standardised depth by averaging across each of the appropriate depth intervals.

For the upper depth (0–15 cm), total carbon was calculated by averaging contributions from three 5cm sub-intervals. The 0–5 cm, 5–10 cm sub-intervals used their respective measured total carbon concentrations, while the 10–15 cm sub-interval used the total carbon recorded for the 10–20 cm depth interval. We repeated this process for the lower depth (15-30 cm), The 15-20 cm sub-interval used the total carbon recorded for the 10-20 cm depth interval, while the 20-25cm and 25-30cm sub-intervals used the total carbon concentration from the 20-40 cm depths.

After estimating the total carbon concentration at both depths 0-15cm and 15-30cm, soil carbon stocks (t C $ha^{-1}$) were calculated using a standard equation (e.g. Cools & De Vos, 2020):

$$C_{stock} = TC \times BD \times D$$

Where, TC denotes total carbon concentration (%), BD denotes bulk density without stones (g $cm^{-3}$), and a unit conversion factor of 0.01 was applied to express stocks in t C $ha^{-1}$. Upper and lower stocks were then summed to yield a total carbon stock estimate for the 0–30 cm profile at each core, and site-level estimates were obtained by averaging across all five cores.

### Supplementary figures

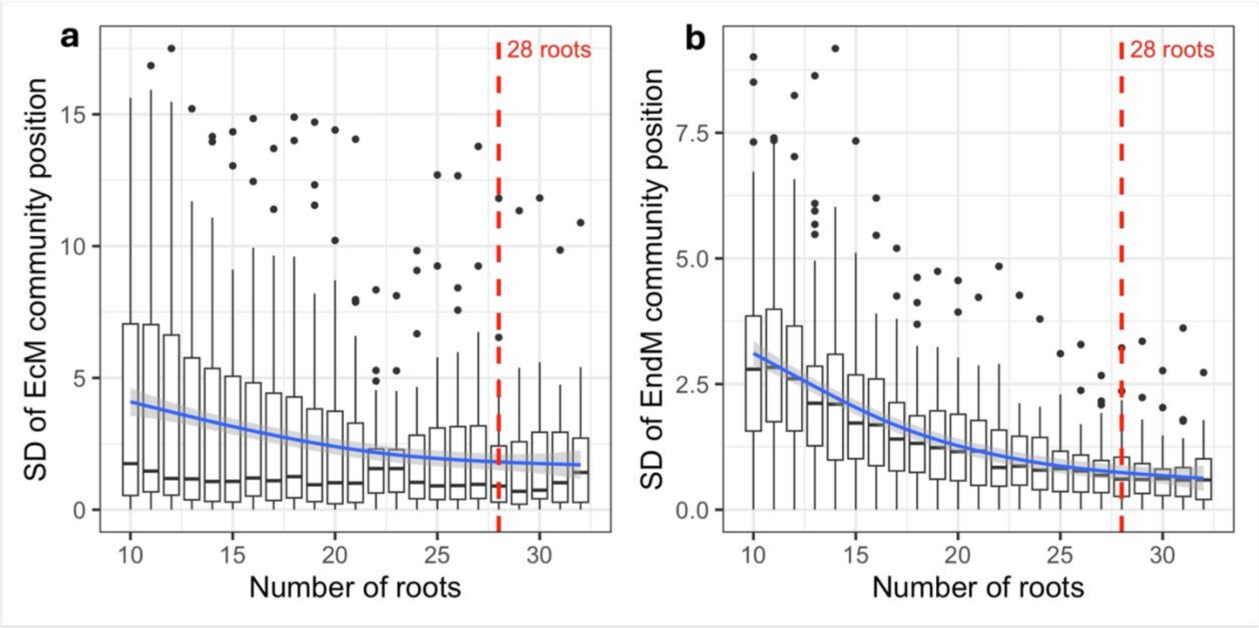



**Figure S1**: **Stabilization of community position in ordination space with increasing sampling effort.** Boxplots show the distribution of standard deviation (SD) of (**a**) Ectomycorrhizal (EcM) and (**b**) Endomycorrhizal (EndM) community composition calculated from 100 repeated random draws of roots for each plot. For each subsample, community composition is represented by the position along the first axis of a PCoA. The smoothed line (LOESS) illustrates the trend of decreasing SD with increasing numbers of roots sampled. The dashed vertical line at 28 roots indicates the chosen sampling threshold, beyond which additional roots provide minimal reduction in SD.

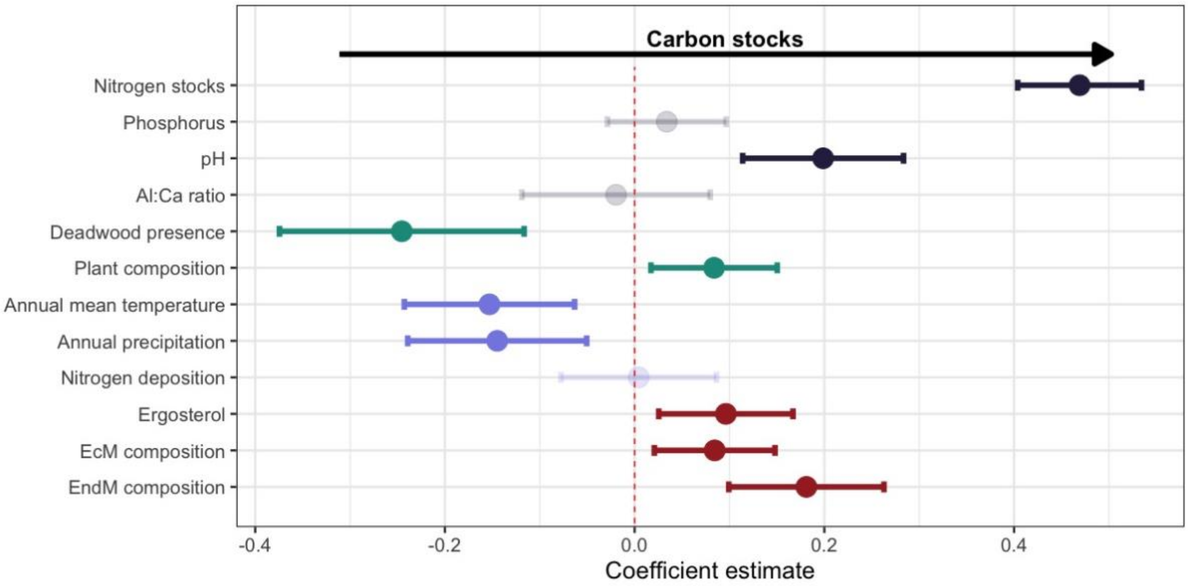


**Figure S2: Drivers of belowground carbon stocks in forests including climate variables.** Outputs from a generalised linear mixed-effects model fitted using glmmTMB assessing the effects of soil chemistry (dark blue), vegetation (green), atmospheric (light blue) and mycorrhizal variables (red) on below-ground carbon stocks across 44 forest sites. The model additionally includes annual mean temperature and annual mean precipitation derived from CHELSA (Karger et al. 2017), and does not explicitly account for spatial structure. Points and error bars indicate coefficient estimates and 95% confidence intervals, respectively. The horizontal arrow labelled “Carbon stocks” is included as a visual guide to aid interpretation, indicating the direction of association between coefficients and soil carbon stocks (rightward = positive relationship; leftward = negative relationship). All variables except nitrogen deposition, plant and fungal composition were log-transformed prior to analysis, and all variables were scaled by their standard deviation to aid comparison. Composition is derived from PCoA 1 of plant, EcM fungal and EndM fungal PCoAs (see Methods; Fig. 1). Significant relationships ($p < 0.05$) are identified by coloured bars and insignificant model estimates are translucent**.**

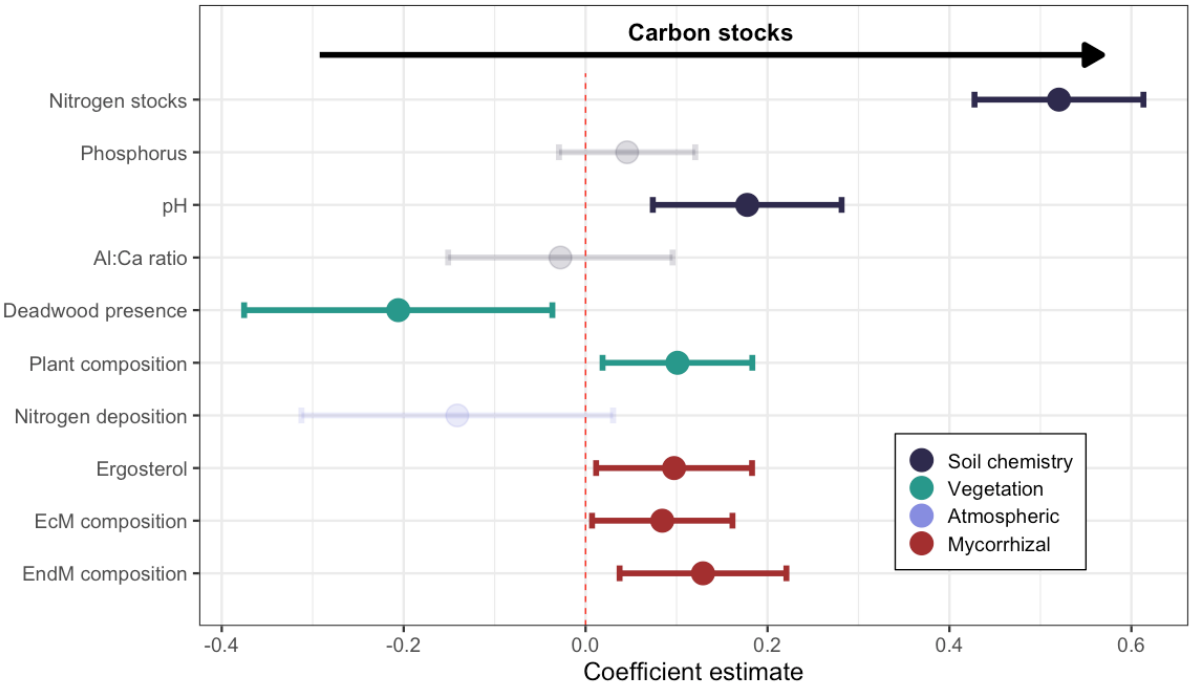


**Figure S3: Drivers of belowground carbon stocks in forests without ericoid OTUs.** Outputs from a generalised linear mixed-effects model fitted using glmmTMB assessing the effects of soil chemistry (dark blue), vegetation (green), atmospheric (light blue) and mycorrhizal variables (red) on below-ground carbon stocks. Points and error bars indicate coefficient estimates and 95% confidence intervals, respectively. The horizontal arrow labelled “Carbon stocks” is included as a visual guide to aid interpretation, indicating the direction of association between coefficients and soil carbon stocks (rightward = positive relationship; leftward = negative relationship). All variables except nitrogen deposition, plant and fungal composition were log-transformed prior to analysis, and all variables were scaled by their standard deviation to aid comparison. Similar to our main analyses composition is derived from PCoA 1 from ordination steps, but EndM composition does not include ErM OTUs (see Methods). As ErM roots were omitted, the total number of plots reaching a sufficient number of roots to be included in this analysis is lower ($N = 42$). Significant, relationships ($p < 0.05$) are identified by coloured bars and insignificant model estimates are translucent**.**

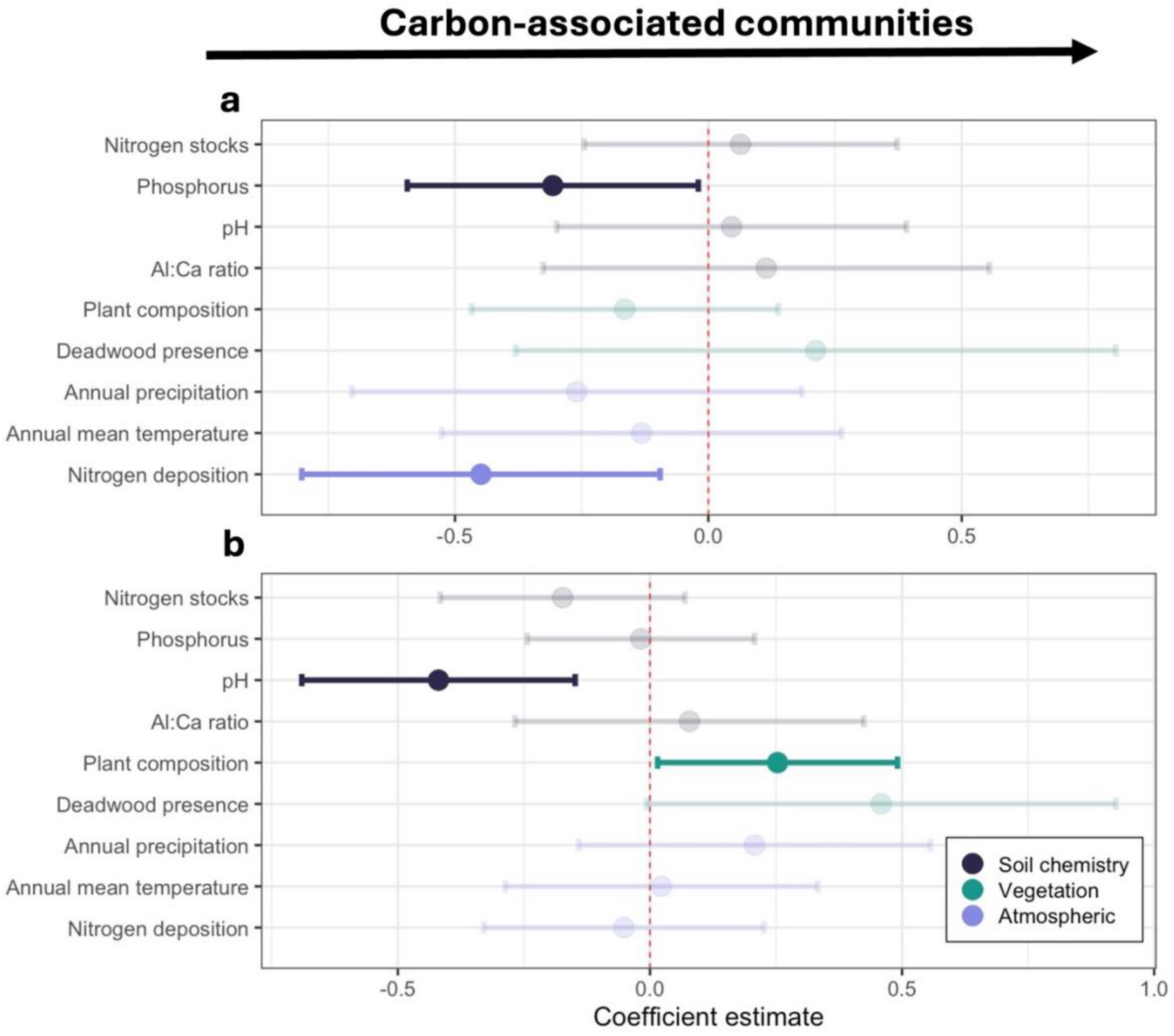


**Figure S4: Drivers of fungal community composition along major axes of variation.** Coefficient outputs from linear mixed-effects models fitted using glmmTMB (Brooks et al. 2017), assessing the effects of soil chemistry (red), vegetative (green) and atmospheric (blue) variables on fungal community composition. Models form the basis of the structural equation model (Fig. 2d). Panels show results for (**a**) EcM composition and (**b**) EndM composition. Points and error bars indicate coefficient estimates and 95% confidence intervals, respectively. The horizontal arrow labelled “Carbon-associated communities” is included as a visual guide to interpretation, indicating the direction of association between coefficients and the compositional axis (rightward = communities more associated with higher carbon-stocks; leftward = weaker association). EcM and EndM community composition were quantified as the first principal coordinate (PCoA 1) derived from separate EcM and EndM PCoAs. All predictor variables were scaled by their standard deviation to aid comparison. Significant relationships ($p < 0.05$) are shown with opaque symbols, while non-significant estimates are displayed transparently.

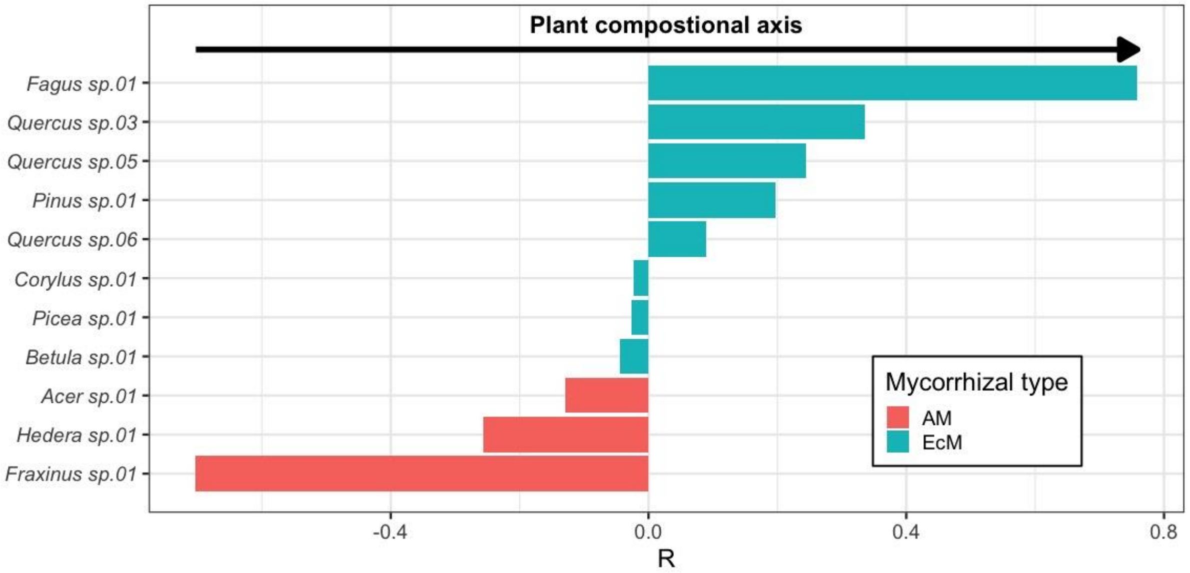


**Figure S5: Plant composition axis and the relative abundance of different plant species.** Pearson’s correlation coefficients (R) between plant composition axis and the relative abundances of dominant plant taxa. The plant compositional axis represents the first principal coordinate (PCoA 1) from our plant community PCoA which was generated using sequences extracted from all mycorrhizal roots collected across all 44 plots (see Methods). Bars represent correlation coefficients for individual plant taxa, coloured by mycorrhizal association (AM = red; EcM = blue).

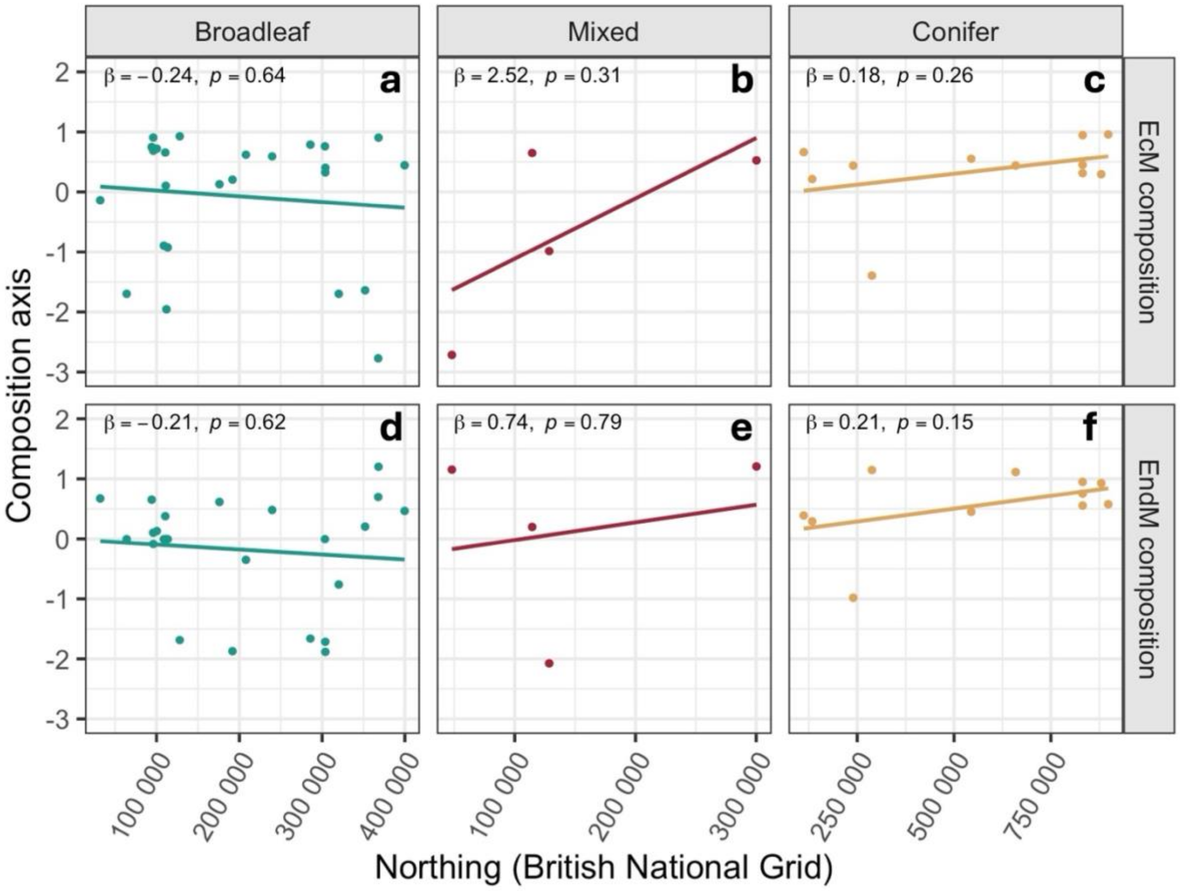


**Figure S6: Correlation between latitude and mycorrhizal composition.** Linear relationships between latitude and ordination axis 1 scores for ectomycorrhizal (EcM; **a–c**) and endomycorrhizal (EndM; **d–f**) community composition, shown separately for broadleaf (green; $n = 28$), mixed (red; $n = 4$), and conifer (yellow; $n = 12$) forests. Points represent individual forest sites, and solid lines show the fitted relationship between latitude and community composition. Values shown within panels give the standardised regression coefficient ($\beta$) and the associated p-value.

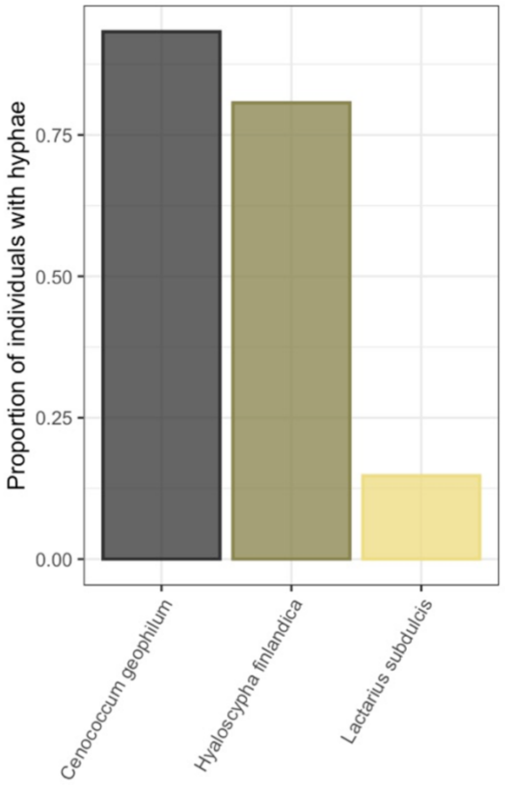


**Figure S7: Proportion of individuals exhibiting hyphal structures across dominant ectomycorrhizal taxa.** Bars show the proportion of sampled individuals where hyphal structures were observed for *Cenococcum geophilum* (black; $n = 100$), *Hyaloscypha finlandica* (olive; $n = 92$), and *Lactarius subdulcis* (pale yellow; $n = 104$).
